# Critical neural dynamics links neural scale invariance to Weber’s law and predicts its breakdown in humans

**DOI:** 10.64898/2026.11.30.770305

**Authors:** Paul Manuel Müller, Robert Terziev, Malgorzata Smyk, Martin Holtkamp, Christian Meisel

**Author notes:** Correspondence: Christian Meisel. Equal contribution (Paul Manuel Müller, Robert Terziev).

## Abstract

Perception remains sensitive across orders of magnitude in stimulus intensity, a property captured by Weber’s law, yet the general neural principle underlying this scale-invariant behavior - and predicting how it should fail - remains unclear. Here, we show that scale-invariant neural response statistics are sufficient to generate Weber’s law and that perturbations of the dynamical regime produce predictable deviations from it. Analytically, we derive Weber scaling from scale-family neural response distributions, independent of neural architecture, response distribution, encoding mechanism or scaling exponent. We then show in a branching-process neural network that critical dynamics provides a concrete dynamical realization of this principle: near criticality, responses become scale-free and Weber-like scaling emerges, whereas shifts toward subcritical and supercritical dynamics produce increasingly negative and positive Weber-fraction slopes, respectively. We tested the subcritical prediction using antiseizure medication as a pharmacological perturbation expected to reduce network excitability. Increasing medication load was associated with shorter temporal correlations in both the model and an independent human intracranial EEG cohort, consistent with reduced scale-free dynamics. Crucially, in a human psychophysics study prospectively designed to test the model-derived directional prediction, increasing medication load produced progressively more negative Weber-fraction slopes in two visual tasks. Together, these findings identify neural scale invariance as a general basis for Weber’s law and show how changes in network dynamics can predict its systematic breakdown in human perception.

## Introduction

Biological systems encode change relative to background, enabling sensitivity across orders of magnitude in input. In perception, this principle is captured by Weber’s law: the just-noticeable difference (JND), or discrimination threshold, scales with stimulus intensity, a relationship observed across nearly all sensory modalities^1–3^. Despite its broad empirical support, the neural basis of this scale-invariant behavior remains unresolved. Existing accounts have explained relative or Weber-like perceptual scaling through mechanisms including normalization, adaptive gain control, efficient coding and specific forms of sensory encoding and evidence accumulation^4–7^. These mechanisms can reproduce Weber-like behavior, but provide limited predictions for how changes in the global dynamical state of neural networks should alter the law itself. In particular, a general neural principle that explains both why Weber scaling emerges and how it should systematically break down when network dynamics are perturbed has been lacking. This question is relevant beyond normal perception because failures of scale-invariant behavioral scaling have been reported in several brain disorders: individuals with autism show systematic violations of Weber’s law across visual and haptic perception^8^, while patients with Huntington’s disease show violations of the scalar property of interval timing^9^. Such findings raise the possibility that Weber-like scaling reflects a general property of neural population dynamics rather than solely modality-specific sensory mechanisms^10^.

A natural candidate for such a general principle is scale invariance of neural responses. If response distributions at different stimulus intensities are related primarily by a change in scale, discrimination can depend on relative rather than absolute differences in stimulus magnitude. Importantly, such scale-invariant response statistics need not depend on a particular neural architecture or encoding scheme and could, in principle, arise through different dynamical mechanisms. Critical neural dynamics provides one biologically plausible network-level realization. In networks of excitable elements, effective interaction strength controls the transition between subcritical dynamics, in which activity rapidly decays, and supercritical dynamics, in which activity propagates extensively^11,12^. Near the critical point separating these regimes, activity becomes scale-free, exhibiting long-range correlations and other signatures of scale invariance^13–17^. Networks composed of elements with individually limited dynamic ranges can collectively encode a substantially broader range of inputs, with dynamic range and sensitivity to weak stimuli maximized near criticality^18^. These properties suggest that critical dynamics could generate the scale-invariant neural response statistics required for Weber-like discrimination while, importantly, departures from this regime might produce systematic deviations from Weber scaling.

This possibility generates a testable link between network excitability and perception. Previous computational and experimental work has shown that antiseizure medications (ASMs) can reduce effective network excitability and shorten temporal correlations in cortical activity, consistent with a shift toward more subcritical dynamics^14,19–22^. If Weber-like scaling depends on scale-invariant neural dynamics, such a perturbation should not merely impair discrimination nonspecifically. Rather, it should alter how discrimination thresholds scale with stimulus intensity in a predictable manner.

Here, we separate the general principle of neural scale invariance from one specific dynamical mechanism that can realize it. We first show analytically that scale-family neural response statistics are sufficient to produce Weber’s law, irrespective of neural architecture, response distribution, encoding mechanism or scaling exponent. We then ask whether critical neural dynamics provides a concrete network implementation of this principle and whether departures from the critical regime predict systematic violations of Weber-like scaling. In a branching-process neuronal network, Weber-like scaling emerges near criticality, where dynamics becomes scale-free, whereas shifts toward subcritical and supercritical regimes produce directionally opposite deviations: increasingly negative and positive Weber-fraction slopes, respectively. Finally, we test the subcritical arm of this prediction in humans using ASMs as a directional pharmacological perturbation. Increasing ASM load is associated with reduced temporal correlations in both the model and an independent human intracranial EEG cohort and, in a prospective psychophysics cohort specifically designed to test the model-derived prediction, with increasingly negative Weber-fraction slopes in two visual tasks. Together, these results establish a general link between neural scale invariance and Weber’s law and show that perturbations of network dynamics predict the direction of its breakdown in human perception.

## Results

### Scale-free neural responses imply Weber’s law

We first derive a general relationship between scale-free neural response statistics and Weber’s law (Supplementary Materials for details). A defining property of systems near criticality is scale invariance: their activity exhibits self-similar statistics across scales^23,24^. Motivated by this property, we assume only that neural response statistics are self-similar across stimulus intensities and can therefore be described by a scale-family distribution. Under this assumption, we show that the Fisher information carried by the neural population, i.e. the amount of information its activity provides for distinguishing nearby stimulus intensities, necessarily decreases inversely with the square of stimulus intensity (Supplementary Materials, Equation S5). Because discrimination thresholds scale inversely with the square root of Fisher information^25,26^, the just-noticeable difference (JND) increases in direct proportion to stimulus intensity, yielding Weber’s law. Thus, scale-family neural response statistics are sufficient to generate Weber-like perceptual scaling, irrespective of neural architecture, response distribution, encoding mechanism or scaling exponent. Thus, scale-family neural response statistics provide a general statistical basis for Weber-like perceptual scaling. Critical dynamics represents one biologically plausible mechanism for generating such scale-invariant responses and therefore provides a concrete dynamical setting in which this principle can be tested.

### Critical dynamics predicts the directional breakdown of Weber scaling

Our analytical result establishes that scale-family response statistics are sufficient for Weber’s law. We next asked whether critical network dynamics provides a concrete dynamical realization of this principle and whether departures from criticality produce systematic violations of Weber-like scaling. We tested this prediction in a parsimonious branching-process model in which network excitability could be varied across subcritical, critical and supercritical regimes^19,27,28^. Network excitability, *λ*, defined as the largest absolute eigenvalue of the connectivity matrix, reflects the propensity of activity to propagate through the network and thus provides a control parameter for tuning the system into and out of the critical regime. In biological networks, network excitability emerges from the effective interaction strength between network elements and is shaped by factors such as the balance between excitation and inhibition and pharmacological modulation by antiseizure medication (ASM)^19,21^.

Network dynamics exhibited a phase transition of the average activity from vanishing to saturating activity at *λ* ≈ 1 (Fig. 1A, black line). Near criticality, the autocorrelation function (ACF) approached a power-law decay, the hallmark of scale-free dynamics, whereas away from criticality it decayed exponentially, reflecting the emergence of a characteristic timescale^14,29^. We therefore quantified temporal correlations (TCs) from the decay of the ACF as a temporal signature of scale-free dynamics. Accordingly, at low network excitability (*λ* < 1), the activity of neurons ceased, and TCs were short (Fig. 1A, B). At high network excitability (*λ* > 1), the system entered a supercritical regime in which activity was rapidly amplified, while TCs remained short. Near *λ* ≈ 1, TCs reached their maximal duration, consistent with a power-law decay of the ACF as a signature of scale-free critical dynamics (Fig. 1A, B).

**Figure 1:**
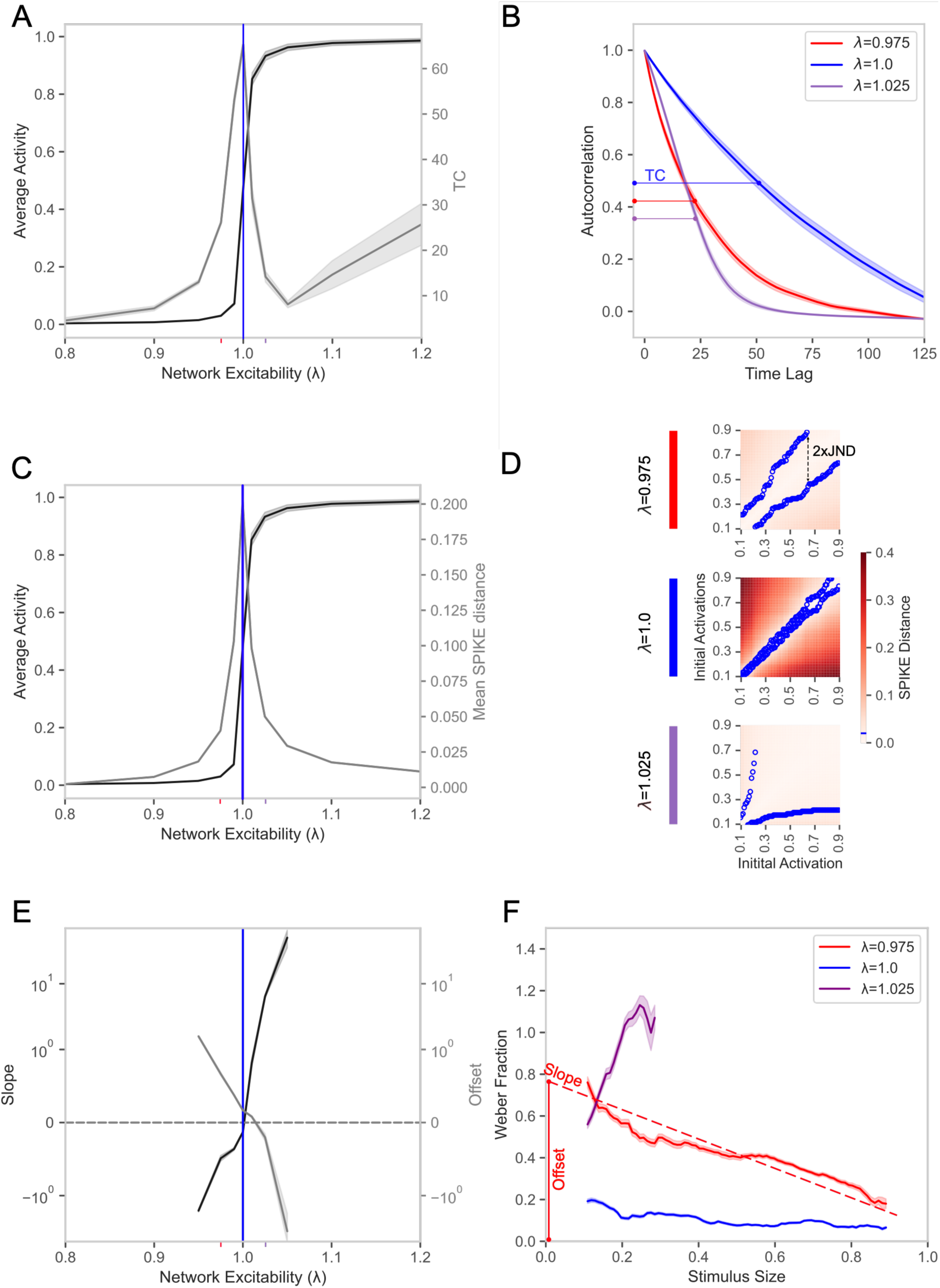
Critical network dynamics provides a dynamical realization of Weber-like scaling. **A,** Phase transition in the order parameter (mean activity, black), coinciding with a peak in temporal correlations (gray). **B,** The autocorrelation function for three different network excitability regimes *λ* ∈ {0.975, 1.0, 1.025} decays slowest for the critical *λ* ≈ 1. Temporal correlations (TCs) are assessed from the decay of the autocorrelation function. TCs are short in the subcritical and supercritical regimes, whereas near criticality the autocorrelation function decays approximately as a power law, consistent with scale-free temporal dynamics. **C,** Mean SPIKE distance between stimulus-evoked activity trajectories as a function of network excitability. Trajectory separation is maximal near the critical point. **D,** Spike distance between simulations with different initial activation strengths for networks with *λ* ∈ {0.975, 1.0, 1.025}. Blue dots mark the first crossing of the response threshold ΔR=0.02. For a fixed initial activation, the vertical (or horizontal) distance between two blue dots marks the just noticeable difference (JND) for this activation. **E,** Fitted slope (black) and offset (gray) of the Weber fraction as a function of network excitability. Weber-like scaling emerges near *λ* ≈ 1, where the slope approaches zero. Together, these results show that scale-free neural dynamics maximizes trajectory separation and gives rise to Weber-like perceptual scaling. **F,** Weber fractions (JND divided by stimulus intensity, Δ*s*_JND_/*s*) for three different *λ* ∈ {0.975, 1.0, 1.025}, corresponding to subcritical, critical and supercritical dynamics, respectively. Under Weber’s law, the Weber fraction is independent of stimulus intensity, corresponding to a slope of zero. Error bars indicate standard error.

We next asked whether scale-free temporal dynamics enhanced the separation of stimulus-evoked responses. Rather than assuming a particular downstream decoder, we quantified the SPIKE distance^30^ between activity trajectories evoked by different initial stimuli, thereby measuring a decoder-agnostic measure of response-trajectory dissimilarity. At low network excitability (*λ* < 1), the rapidly decaying - and thus similar - stimulus responses resulted in small SPIKE distances (Fig. 1C, D). At high excitability (*λ* > 1), activity was amplified toward saturation, likewise reducing differences between trajectories. Near *λ* ≈ 1, where temporal correlations were longest and the ACF showed approximately scale-free decay, stimulus-dependent differences persisted for longer and SPIKE distances reached their maximum (Fig. 1C). This indicates that the dynamics becomes maximally sensitive to changes in stimuli at this point.

We next tested whether this enhanced trajectory separation translated into Weber-like discrimination. For each reference stimulus, we determined the smallest increase and decrease in the number of initially activated neurons that produced a response difference exceeding an arbitrarily predefined SPIKE-distance criterion (*ΔR* = 0.02; results were similar for a reasonable range of thresholds, Suppl. Figs. S1-S6). Their mean absolute value was defined as the just-noticeable difference (JND). The relationship between JND and stimulus intensity varied systematically with network excitability. If Weber’s law holds, the Weber fraction, defined as the JND divided by stimulus intensity, remains constant. To quantify deviations from Weber’s law, we fitted a linear regression to the Weber fraction as a function of stimulus intensity (Fig. 1F). Weber-like scaling corresponds to a slope of zero. Subcritical networks showed negative slopes and supercritical networks positive slopes, whereas near (*λ* ≈ 1), where temporal dynamics was approximately scale-free, the slope approached zero (Fig. 1E, F). The fitted intercept (offset) also varied systematically, being positive in the subcritical regime, negative in the supercritical regime, and crossing a small positive value near criticality.

Thus, Weber-like scaling was strongest near the scale-free regime, where TCs were longest and the ACF most closely approximated a power law, and progressively deteriorated as a characteristic timescale emerged. Importantly, the direction of this deterioration depended on the dynamical regime: shifts toward subcritical dynamics produced increasingly negative Weber-fraction slopes, accompanied by larger offsets, whereas shifts toward supercritical dynamics produced positive slopes. The model therefore predicts not only the loss of Weber-like scaling away from criticality, but also the direction of its breakdown.

### Antiseizure medication reduces signatures of scale-free neural dynamics

We next used ASM exposure as a biologically relevant perturbation expected to shift cortical networks toward subcritical dynamics^14,19–22^. The model therefore made two sequential predictions for increasing ASM load: a reduction in temporal signatures of scale-free dynamics and a corresponding shift toward increasingly negative Weber-fraction slopes. We tested these predictions in turn.

Previous work has shown that ASMs shorten TCs and shift cortical dynamics away from criticality^14,19,22^. Here, we tested whether this perturbation occurs progressively with increasing ASM load. To account for differences in baseline medication load and TCs, we quantified within-subject (or within-network) changes as the difference in ASM load between high and low medication conditions (ΔASM) and the corresponding difference in TCs (ΔTC). ACFs from the network model showed a faster decay under high than low ASM load, corresponding to shorter TCs (Fig. 2A). Across simulations, increasing ASM load was associated with a progressive reduction in TCs (*ρ* = −0.77, *p* = 1.72*e* − 271; Fig. 2B).

**Figure 2:**
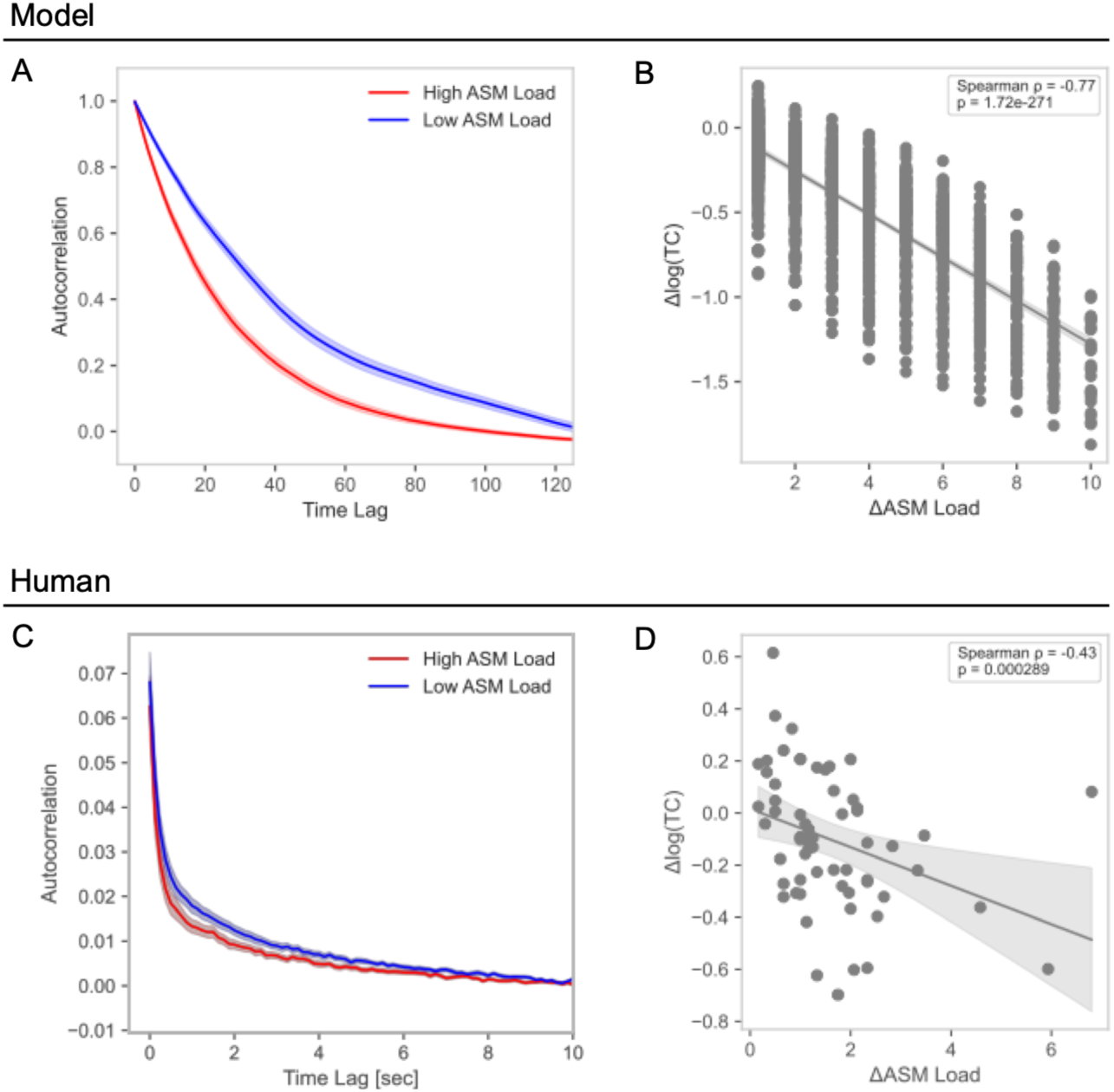
Antiseizure medications systematically reduce scale-free neural dynamics in the network model and in humans. **A,** Autocorrelation functions in the network model under low (blue, ASM load = 1) and high (red, ASM load = 3) ASM load. Increasing ASM load accelerates the decay of the autocorrelation function, corresponding to shorter TCs. **B,** Relationship between changes in ASM load (ΔASM Load) and the corresponding changes in TCs (Δ*TC*) in the network model. Increasing ASM load is associated with progressively shorter TCs. **C,** Autocorrelation functions from iEEG from the same patients under low (blue) and high (red) ASM load, showing faster autocorrelation decay at higher ASM load. We here only included patients with a difference in ASM load of 1.5 or more between their low and high ASM medication days (n=26 patients). **D,** Relationship between changes in ASM load (ΔASM Load) and the corresponding changes in TCs (Δ*TC*) in patients. Increasing ASM load is consistently associated with shorter TCs, closely matching the predictions of the network model. Together, these findings show that ASMs systematically reduce scale-free neural dynamics in both the model and the human cortex. Error bars indicate standard error.

We next asked whether the same relationship was present in patients. Representative ACFs likewise decayed more rapidly under high than low ASM load (Fig. 2C). Across patients, increasing ASM load was consistently associated with reductions in TCs (*ρ* = −0.43, *p* = 0.0003; Fig. 2D), closely matching the predictions of the network model. Together, these results show that increasing ASM load progressively reduces temporal signatures associated with scale-free dynamics in both the model and the human cortex, consistent with a shift toward more subcritical dynamics.

### Human perception shows the predicted directional breakdown of Weber scaling

We finally tested the central prediction that perturbing scale-free neural dynamics would systematically disrupt Weber-like discrimination. In the network model, increasing ASM load progressively altered the relationship between Weber fraction and stimulus intensity (Fig. 3A). Whereas simulations without ASMs exhibited an approximately constant Weber fraction across stimulus intensities, increasing ASM load produced increasingly negative slopes together with larger offsets, consistent with a shift toward subcritical dynamics (*ρ* = −0.71, *p* = 9.32*e* − 113 and *ρ* = 0.91, *p* = 1.65*e* − 279, respectively; Fig. 3B, C).

**Figure 3:**
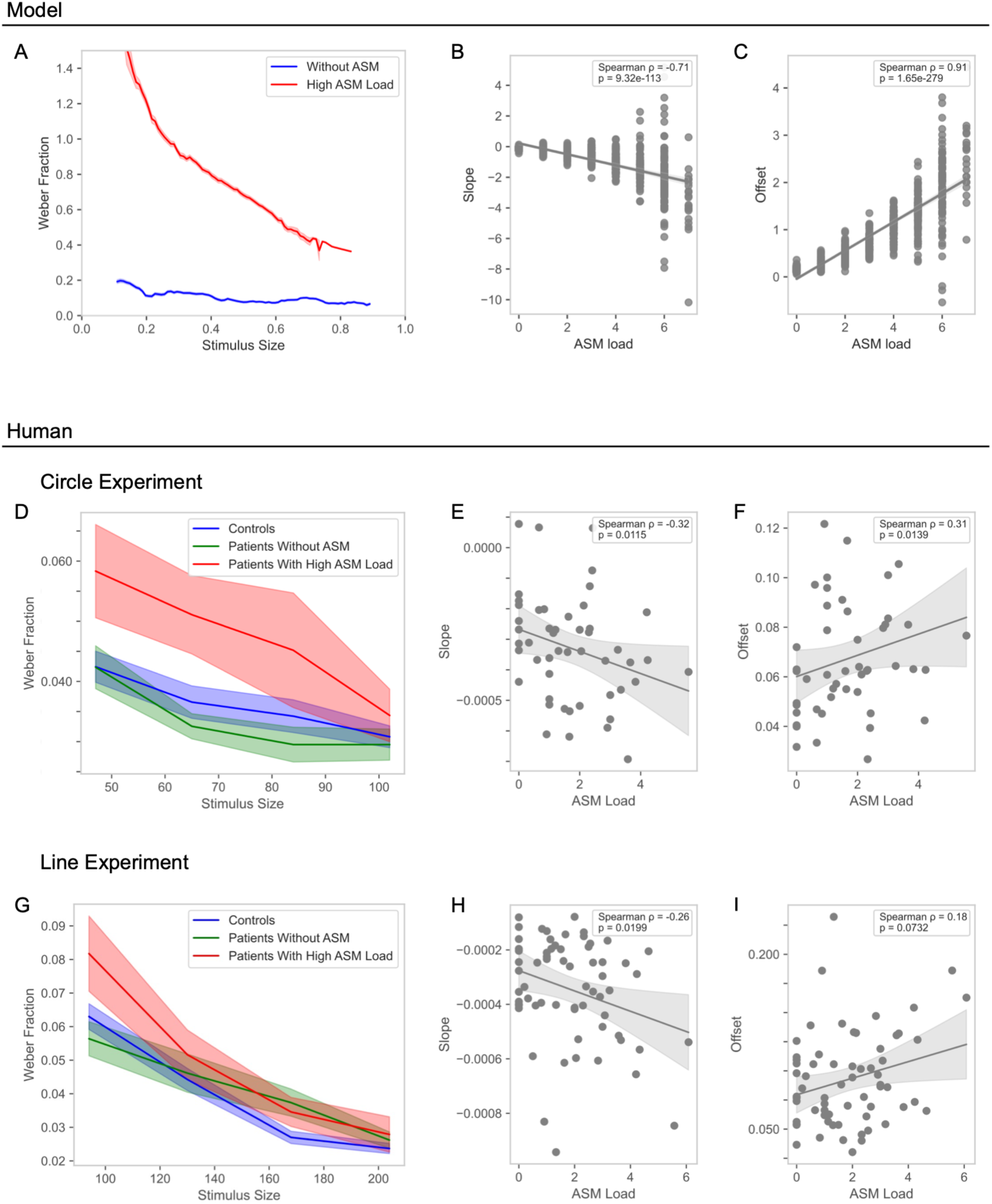
Antiseizure medications systematically disrupt Weber-like scaling in the network model and in humans. **A,** Weber fractions as a function of stimulus intensity in the network model without ASMs (blue) and under high ASM load (red, ASM load=3). **B, C,** Relationship between ASM load and the fitted slope (**B**) and offset (**C**) of the Weber fraction in the network model. Increasing ASM load is associated with progressively more negative slopes and larger offsets, consistent with a shift toward subcritical dynamics. **D, G,** Weber fractions for the circle (**D**) and line (**G**) discrimination tasks in healthy controls (blue), patients without ASMs (green), and patients receiving high ASM loads (red). For visualization only, high ASM loads were defined as values exceeding the epilepsy group-specific mean plus one standard deviation. This approach identified patients in the upper tail of each group’s distribution rather than applying a common absolute threshold. **E, H,** Relationship between ASM load and the fitted slope of the Weber fraction for the circle (**E**) and line (**H**) discrimination tasks. **F, I,** Relationship between ASM load and the fitted offset for the circle (**F**) and line (**I**) discrimination tasks. Across both perceptual tasks, increasing ASM load was associated with progressively more negative slopes; offsets increased significantly in the circle task and showed the same direction of effect in the line task, closely matching the predictions of the network model. Error bars indicate standard error.

Having derived the direction of the behavioural effect from the model, we next prospectively tested this prediction in humans. In both the circle and line discrimination tasks, healthy controls and patients without ASMs exhibited similarly mild negative Weber-fraction slopes with no statistically detectable difference between the groups (*p* = 0.815 and *p* = 0.098, respectively). In contrast, patients receiving high ASM loads showed substantially steeper negative slopes (*p* = 0.016 and *p* = 0.020, respectively; Fig. 3D, G). Across patients, increasing ASM load was associated with progressively more negative slopes in both the circle and line tasks (*ρ* = −0.32, *p* = 0.012 and *ρ* = −0.26, *p* = 0.019, respectively; Fig. 3E, H). The offset likewise increased with ASM load in the circle task (*ρ* = 0.31, *p* = 0.014) and showed a similar trend in the line task (*ρ* = 0.18, *p* = 0.073; Fig. 3F, I). Importantly, the association between ASM load and Weber-fraction slope remained significant after adjustment for age, sex and epilepsy duration in both tasks (circle: *β* = −4.0*e* − 5, 95% CI −7.0*e* − 5 to −0.4*e* − 5, *p* = 0.031; line: *β* = −4.0*e* − 5, 95% CI −7.0*e* − 5 to −1.0*e* − 5, *p* = 0.018). None of these covariates (age, sex and epilepsy duration) independently predicted the Weber-fraction slope in either task (all *p* > 0.110), indicating that the association with ASM load was robust to adjustment for these potential confounders. The ASM–slope association was also robust to variation of the participant-level threshold, remaining stable in the line task and consistently negative, with increasing magnitude at higher fit quality, in the circle task (Supplementary Fig. S7).

Thus, the behavioral effects of ASMs closely matched the directional predictions of the network model and were consistent with pharmacologically reduced network excitability and a shift toward subcritical dynamics. Together, these results show that pharmacologically reduced network excitability is associated with a systematic distortion of Weber scaling in the direction predicted by the network model.

## Materials & Methods

### Participants and study setting

The study comprised two complementary participant cohorts: a prospective psychophysics cohort used to quantify Weber-like perceptual scaling and an independent retrospective intracranial EEG (iEEG) cohort used to assess the relationship between antiseizure medication (ASM) load and scale-free cortical dynamics. The prospective psychophysics study was designed before participant recruitment to test the model-derived hypothesis that reductions in network excitability associated with increasing ASM load would produce increasingly negative Weber-fraction slopes. The study protocol was approved by the Ethics Committee of Charité – Universitätsmedizin Berlin (EA4/179/24; March 6, 2025).

#### Prospective psychophysics cohort

Participants with epilepsy were prospectively recruited during inpatient treatment at the Epilepsy-Center Berlin-Brandenburg, a tertiary epilepsy care centre, between March 2025 and January 2026. Additionally, healthy controls were recruited. Sample-size considerations were based on a two-sided comparison of participant-level Weber-fraction slopes between participants with and without antiseizure medication (ASM) exposure. Because no previous psychophysical data were available for epilepsy, the anticipated effect was informed by published findings from a related clinical population showing altered Weber-like scaling^8^. Assuming a standardised effect size of Cohen’s (d=0.65), approximately 51 participants per group were estimated to provide 90% power at a two-sided significance level of (α=0.05). The final cohort comprised 105 participants: 45 without ASM exposure, including 34 healthy controls and 11 people with epilepsy, and 60 ASM-treated participants, all of whom had epilepsy (Table S1). Healthy controls and unmedicated participants with epilepsy were additionally analysed as separate reference groups to assess whether epilepsy status alone was associated with Weber-fraction scaling. Further details of the sample-size calculation are provided in the Supplementary Methods. Across all participants, additional medical or neurological conditions likely to interfere with performance on the psychophysical test battery constituted exclusion criteria. These included uncorrected visual impairment, paresis, tremor, clinically relevant sensory deficits, severe polyneuropathy, autism spectrum disorder, and acute cognitive impairment preventing comprehension or completion of the tasks. All participants provided written and verbal informed consent before enrolment.

#### Intracranial EEG cohort

To quantify the effects of ASM load on scale-free cortical dynamics, we analyzed an independent retrospective group of individuals with drug-resistant focal epilepsy who underwent clinically indicated intracranial video-EEG monitoring as part of presurgical evaluation at the Epilepsy Centre Berlin Brandenburg. During monitoring, participants remained hospitalized in the epilepsy monitoring unit, where recordings were obtained during routine daily activities within the constraints of inpatient monitoring, including resting, sleeping, eating, and other sedentary activities. ASM regimens were adjusted as part of routine clinical care, providing repeated recordings from the same individuals under different medication loads. We included only participants for whom recordings were available from at least one day of relatively high ASM load and one day of relatively low ASM load, enabling within-subject comparison of medication-related changes in cortical dynamics. The final cohort comprised 61 participants (Table S2).

### Quantification of antiseizure medication load

For participants under ASM treatment, prescribed daily doses (PDD) were first normalized by their respective defined daily doses (DDD). The ASM load was then calculated as the sum of these normalized ASM loads. For each patient that underwent ASM tapering as part of the clinical video-EEG monitoring, days with the highest and lowest summed ASM load were identified (high and low ASM days).

### Behavioural tests of Weber’s law

Two computerized psychophysical tasks were implemented to assess participants’ visual size and length perception. For both paradigms, participants were seated in a quiet room with their eyes positioned approximately 60 cm from a computer monitor aligned at eye level^8,31^. No strict time limits or timeouts were imposed on individual trials; however, participants were explicitly instructed to resolve the tasks as accurately and quickly as possible to minimize prolonged cognitive deliberation and maintain a consistent speed-accuracy trade-off^32^.

#### Circle size matching task

The first task evaluated visual circle size matching. Participants were required to adjust the size of a test circle to match a simultaneously and continuously presented reference circle. Reference circles were displayed on the left side of the screen with fixed diameters of 25.5, 35.5, 45.5, and 55.5 mm (subtending approximately 2.43°, 3.39°, 4.34°, and 5.30° of visual angle, respectively, at a 60 cm viewing distance). An adjustable test circle appeared on the right side, which participants modulated continuously via a computer mouse (via drag-and-drop and the scroll wheel). Following an initial practice trial, a total of 64 experimental trials featuring randomly varying reference sizes were administered. Following previous work using this paradigm^8^, the just-noticeable difference (JND), Δ*s*_JND_, was defined as the standard deviation of the matched test-circle diameters across all trials at that specific reference size.

#### Line length discrimination task

The second task assessed length discrimination utilizing a horizontal line paradigm. This task was implemented via a custom Python script utilizing the interleaved staircase method as implemented in the PsychoPy library^33,34^. On each trial, participants were presented with a reference line on one side of the monitor and a test line on the opposite side, with the spatial position of the reference line (left vs. right) chosen at random. Four reference line lengths were evaluated: 94, 130, 168, and 204 pixels. For each reference length, two independent, interleaved staircases - one starting 20% above and one starting 20% below the reference length - were executed simultaneously to control for expectation and order effects. Each individual staircase consisted of 25 trials (nTrials=25), utilizing step sizes of 8, 4, 4, 2, 2, 2, and 1% of the reference stimulus length, with a maximum of seven reversals (nReversals=7). For each participant and reference intensity, the JND was defined as the arithmetic mean of the last four reversal values after discarding the first two reversals.

### Neuronal network model

To investigate if Weber’s law could emerge in a system consisting of many neuronal units, we analysed a parsimonious neural network model described in earlier publications^14,19,22^. The model’s dynamical regime was controlled by uniformly scaling the connectivity matrix, thereby varying its spectral radius *λ*, which served as the network-excitability control parameter. Antiseizure medication can be introduced into the model as proposed in^19^. The model consists of *N* = 1024 all-to-all connected neurons with weights drawn from a uniform distribution. Self-connections were omitted and 80% of the neurons were excitatory and 20% inhibitory (positive and negative connection weights, respectively). At each time *t* neuron *i* can be either active *s_i_*(*t*) = 1 or inactive *s_i_*(*t*) = 0. At *t* + 1 a neuron *i* is activated with probability

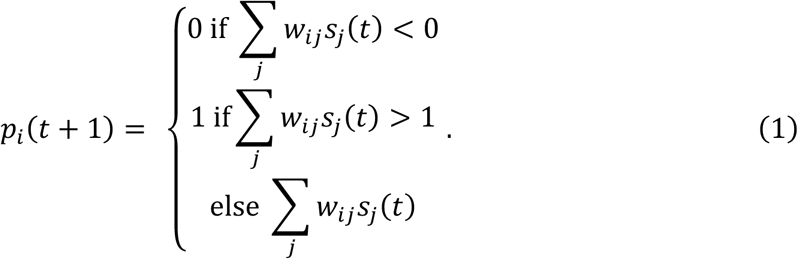

To change the model’s dynamics the whole connectivity matrix can be scaled by one factor which consequently scales the largest absolute eigenvalue *λ* by the same factor. This *λ* can characterize the system: If *λ* < 1, dynamics is subcritical and will eventually vanish. If *λ* > 1, dynamics is supercritical and will eventually saturate. At *λ* ≈ 1 the dynamics is critical and activity on average neither increases nor decreases. Simulations were run until max(t) = 500 and repeated 100 times for each setting.

Following previous work, ASM action was modelled by multiplying outgoing excitatory weights by a factor *f*_exc_ ≤ 1, reflecting reduced excitatory coupling under ion-channel-blocking ASMs^19^. This decreases the spectral radius *λ* and shifts the network toward subcritical dynamics. ASM load was therefore defined relative to the unmedicated critical state *λ* = 1 as ASM load = 100(1 − *λ*). Thus, zero ASM load corresponds to *λ* = 1, with increasing loads progressively reducing network excitability.

### Quantification of Weber’s law in the network model

To quantify Weber’s law in the network model, we first defined the stimulus, *s*, as the number of initially activated neurons, which was varied from 2 to 1022 in steps of 10. The corresponding network response was defined as the complete spatiotemporal activity of the network following stimulus onset. Rather than assuming a particular downstream decoder, we quantified the dissimilarity between responses directly at the level of the neural population dynamics. Specifically, we measured the average SPIKE distance between response trajectories, which captures differences in spike timing across the population and is bounded between 0 (identical responses) and 1 (maximally different responses)^30^. Because any downstream decoder can only exploit differences present in the underlying neural activity, the SPIKE distance provides a general, decoder-independent measure of neural discriminability. For each reference stimulus *s*, we then determined the smallest increase and decrease in the number of initially activated neurons, Δs, that caused the SPIKE distance to exceed a predefined criterion (*ΔR* = 0.02). A just-noticeable difference (JND) corresponds to the stimulus difference Δ*s*_JND_ required to reach this fixed discrimination criterion (Supplementary Material). In the model, Δ*s*_JND_ was defined as the mean absolute value of these positive and negative stimulus differences, Δs. The SPIKE-distance criterion was chosen to ensure that JNDs remained measurable over a broad range of network excitabilities while avoiding ceiling and floor effects. Importantly, the results were robust to reasonable variations of this criterion (Supplementary Materials, Figs. S1-S6). Finally, to ensure that measured response differences reflected changes in stimulus intensity rather than stochastic fluctuations of the model, simulations with identical network initialization were performed using the same random-number sequence. Similarity estimates in the model can be noisy and non-smooth in a single, finite-sized model run. Therefore, we bootstrapped the SPIKE-distance by first aggregating 10 random runs and averaging the SPIKE-distance from these runs. This was repeated 100 times, and JNDs and subsequent steps were calculated from these newly resampled SPIKE-distances.

### Weber slope and offset

Once the just-noticeable differences (JNDs), Δ*s*_JND_, had been estimated in either the network model or the behavioural data, adherence to Weber’s law was assessed. Weber’s law predicts that Δ*s*_JND_ is proportional to stimulus intensity *s*:

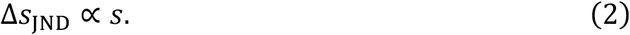

A formal derivation of Weber’s law from scale-free response statistics is provided in the Supplementary Materials. To quantify deviations from this relationship, we fitted the Weber fraction as a linear function of stimulus intensity:

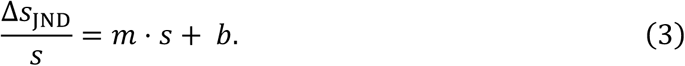

If Weber’s law holds, the Weber fraction is independent of stimulus intensity and the fitted slope is therefore *m* = 0, while the intercept *b* corresponds to a constant Weber fraction, *b* = *C*_wf_. Hereafter, *m* and *b* are referred to as the slope and offset, respectively (Figure 1 F). Non-zero slopes indicate systematic deviations from Weber’s law. Weber-fraction slope was the primary measure of deviation from Weber’s law; offset was analysed as a secondary descriptor of the scaling relationship. The slope and offset are estimated by least-squares fitting using the curve_fit function in SciPy^35^. Before fitting, JND values exceeding the group median by more than three interquartile ranges were excluded to limit the influence of extreme observations. Participant-level fits with *R*^2^ > 0.3 were retained for the primary analysis. To assess whether the observed association between ASM load and Weber-fraction slope depended on this fit-quality criterion, we repeated the analysis across minimum *R*^2^ thresholds ranging from 0 to 0.5 and recalculated the Spearman correlation between ASM load and Weber-fraction slope at each threshold (Supplementary Fig. S7).

### Temporal correlations

Temporal correlations (TCs) quantify the persistence of neural activity over time and are maximal near criticality^15,24,36^. Specifically, near criticality, the autocorrelation function (ACF) approaches a power-law decay, reflecting the absence of a characteristic timescale indicative of scale-free dynamics, whereas away from criticality it decays exponentially as a characteristic timescale emerges^14,29^. TCs quantify the decay of the ACF and were therefore used as a proxy for dynamical scale-freeness following previously established procedures^14,19^.

In the network model, ACFs are first calculated from the average firing trace of each model run. Second, the zeroth lag value is discarded as it is one by definition and the initial decline from zeroth to first lag mostly reflects the stochastic nature of the model. Third, the median value between 1/3 and 1/2 of the ACF is extracted as baseline. This accounts for a potential offset of the ACF and estimation errors at high lag values due to the finite size estimation of the ACF. Last, the TC value is then defined as the first crossing of the ACF below half the difference between the first lag value and this baseline

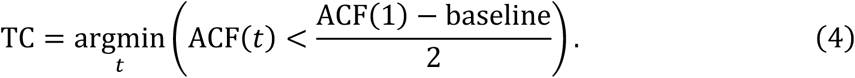

Therefore, TCs in the model have a minimal value of one lag.

We derived TCs from intracranial EEG (iEEG) as previously reported^14,22^. High-*γ* power fluctuations were analyzed because they most accurately reflect local neuronal spike-rate variations^37–39^. Median high-*γ* power (56–96 Hz) was computed in non-overlapping 125 ms windows using Welch’s method with a Hann window, yielding a temporal resolution of 125 ms and a frequency resolution of 8 Hz. The resulting power values were log-transformed (base 10) for normalization. ACFs of the high-*γ* power time series were then calculated for each iEEG channel using consecutive 120 s windows. Temporal correlations (TCs) were defined as the decay time of the ACF, corresponding to the first lag at which the ACF dropped below half the difference between the first-lag value and the baseline, where the baseline was defined as the median ACF value between 40 and 60 s. Consequently, lag values covered nearly three orders of magnitude, ranging from 0.125 to 60 s. The ACF value at zero lag was excluded because it is fixed at one by definition, independent of noise or data quality, and could therefore obscure the true decay dynamics of the ACF. As a result, the minimum possible TC was 125 ms in iEEG. To improve the robustness of TC estimates, ACFs were aggregated across multiple 120 s windows by taking their median before estimating the decay time. Because slow-wave sleep (SWS) has been shown to influence temporal correlations (TCs)^14,22^, all subsequent analyses were restricted to non-SWS periods. To identify SWS across the wake-sleep continuum, sleep stages were first classified in 30 s windows using a previously validated algorithm^40^. Briefly, a vigilance index was computed and, for each recording day, SWS was defined as epochs with a vigilance index exceeding one standard deviation above the daily mean^40^. To match the temporal resolution of the TC analysis, which was performed in consecutive 120 s windows, the 30 s sleep classifications were aggregated accordingly. A 120 s window was labeled as SWS if at least one of its four constituent 30 s epochs was classified as SWS; otherwise, it was labeled as non-SWS. Only non-SWS windows were retained for subsequent TC analyses.

### Statistical analysis

For comparisons between groups, we used two-sided Mann–Whitney (U) tests. Because ASM load represents a composite dosing index without guaranteed linear pharmacodynamic scaling, monotonic associations were assessed using Spearman rank correlation. Directional associations predicted a priori by the network model were assessed using one-sided Spearman rank correlations; all other statistical tests were two-sided. To assess whether the association between ASM load and Weber-fraction slope was robust to potential demographic and clinical confounders, we additionally fitted multivariable ordinary least-squares regression models including ASM load, age, sex, and epilepsy duration as predictors. Heteroscedasticity-robust (HC3) standard errors were used for inference.

## Discussion

Here, we identify neural scale invariance as a general principle underlying Weber-like perceptual scaling and show how perturbations of network dynamics can predict its systematic breakdown. We show analytically that scale-family neural response statistics are sufficient to generate a constant Weber fraction, independent of neural architecture, response distribution, encoding mechanism or scaling exponent. We then show that critical neural dynamics provides one concrete network-level realization of this principle. In a branching-process network, Weber-like scaling emerged near criticality, where dynamics became scale-free, whereas shifts toward subcritical and supercritical regimes produced opposite deviations, with increasingly negative and positive Weber-fraction slopes, respectively. We tested the subcritical arm of this prediction pharmacologically. Increasing antiseizure medication (ASM) load reduced temporal signatures of scale-free dynamics in both the model and human intracranial recordings and, in an independent prospective psychophysics cohort, produced progressively more negative Weber-fraction slopes in two visual tasks, as predicted for reduced network excitability.

These findings distinguish a general statistical principle from a particular dynamical mechanism. Scale-invariant neural response statistics are sufficient for Weber-like behaviour regardless of how those statistics are generated, while critical dynamics provides a particularly parsimonious network-level mechanism for generating them. Importantly, the criticality framework contributes an additional prediction beyond the emergence of Weber scaling itself: changes in network excitability predict how Weber’s law should systematically fail (Fig. 4). Existing accounts have explained relative or Weber-like sensory scaling through mechanisms including normalization and adaptive gain control, or through specific assumptions about sensory encoding, efficient coding and downstream evidence accumulation^4–7^, while offering limited predictions about how shifts in global neural dynamics should systematically alter Weber-like scaling. Criticality provides a natural mechanism for generating such scale-free statistics while simultaneously maximizing dynamic range, information transmission, and sensitivity to inputs^18,41^. Consistent with these properties, stimulus-evoked trajectories in our model were maximally separated near the scale-free regime, allowing relative stimulus differences to remain discriminable across a broad input range. Importantly, the framework also predicts its own failure mode: once network dynamics acquires a characteristic scale, Weber-like scaling is no longer generally expected. The systematic and directionally consistent deviations observed as network excitability moved away from criticality therefore provide information beyond the observation of Weber’s law itself.

**Figure 4:**
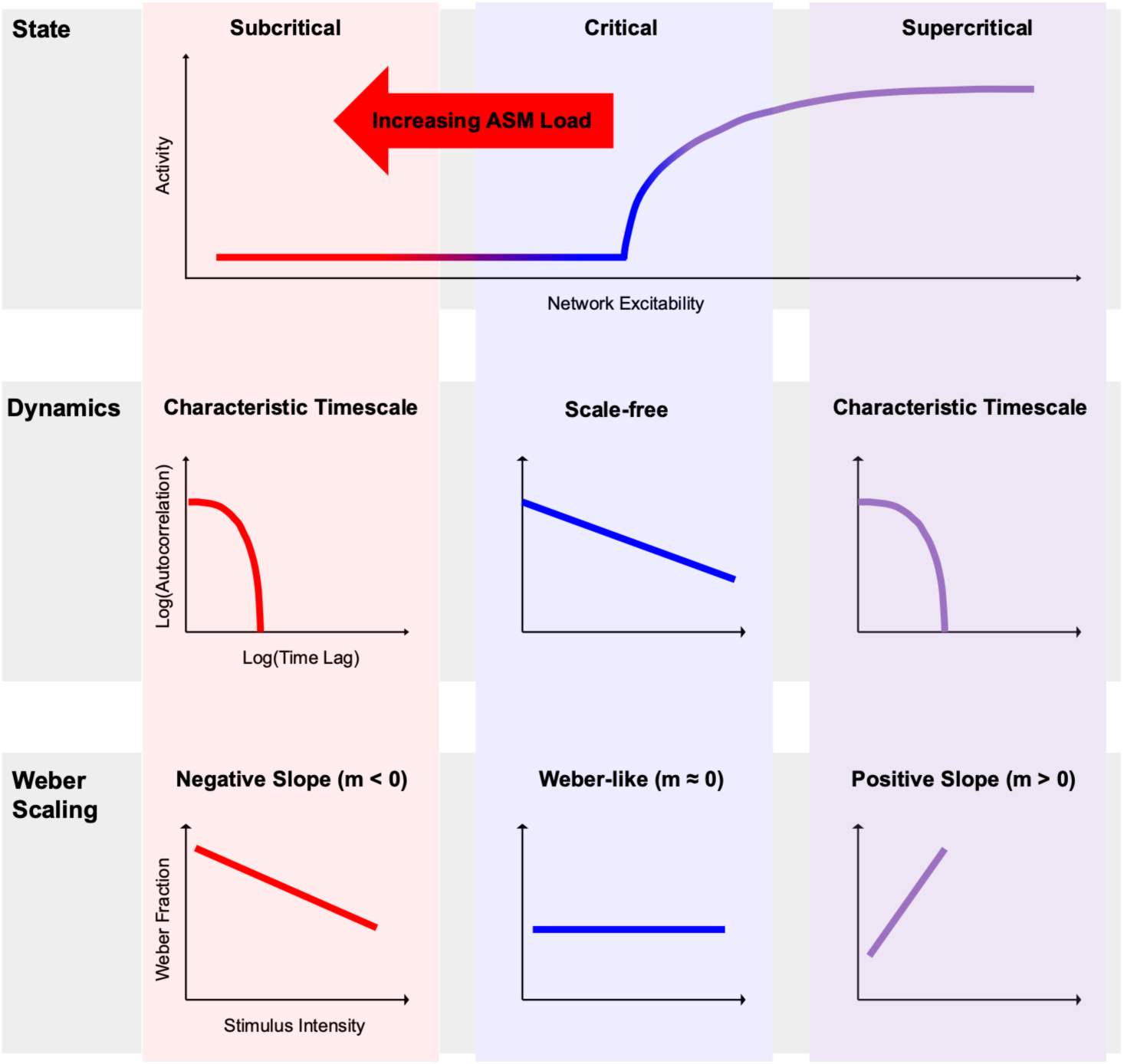
Schematic summary linking neural scale invariance, network dynamics and the directional breakdown of Weber-like perceptual scaling. Network excitability controls the transition between subcritical, critical and supercritical dynamical regimes. Near criticality, neural activity exhibits scale-free temporal dynamics without a characteristic timescale and Weber-like perceptual scaling, corresponding to an approximately constant Weber fraction across stimulus intensities. Departures from criticality introduce characteristic timescales and produce directionally opposite deviations from Weber-like scaling: subcritical dynamics yields increasingly negative Weber-fraction slopes, whereas supercritical dynamics yields positive slopes. Increasing antiseizure medication (ASM) load reduces network excitability and shifts dynamics towards the subcritical regime. The resulting prediction of increasingly negative Weber-fraction slopes was tested prospectively in the human psychophysics cohort.

More broadly, the dynamical component of our framework adds a new behavioral prediction to the criticality hypothesis. Criticality has been proposed to organize neural systems near a dynamical state that supports efficient information processing^42^, and deviations from this state have been linked to changes in cognition, vigilance, pharmacological state, and disease^13,14,19,43–49^. Our findings do not imply that criticality is the only mechanism capable of producing Weber’s law; rather, they show that a defining property of critical systems, i.e. scale-freeness, is sufficient to produce it and predicts how it should deteriorate when the underlying dynamics is perturbed. The agreement between this prediction, the network model, intracranial cortical dynamics, and human behavior therefore provides an independent functional consequence of the criticality hypothesis that can be tested in other physiological and pathological settings. Because ASM exposure was not experimentally assigned due to the clinical setting, and neural dynamics and perception were assessed in independent cohorts, these human data provide convergent tests of the predicted relationships rather than evidence for within-subject causal mediation.

This framework may be particularly relevant to conditions in which Weber-like behavioural scaling is altered. Hadad and Schwartz reported systematic violations of Weber’s law in autism, with Weber fractions decreasing rather than remaining constant with increasing stimulus magnitude^8^. Similarly, Agostino and colleagues found a violation of the scalar property of interval timing in Huntington’s disease, with normalized temporal variability differing systematically across interval magnitudes^9^. Notably, the framework predicts not only that pathological states may violate Weber-like scaling, but also the direction of this violation: both observations fall on the subcritical side of our model prediction, in which normalized discrimination variability decreases with increasing stimulus magnitude. This directional concordance across distinct disorders and behavioural domains raises the possibility that apparently heterogeneous impairments of scale-invariant behaviour may reflect a common departure of neural dynamics from a scale-free operating regime.

Importantly, neither study directly assessed network criticality, and this correspondence therefore constitutes a prediction of our framework rather than evidence that neural dynamics in autism or Huntington’s disease are subcritical. In autism, altered excitation–inhibition balance and intrinsic neural timescales have been reported, although the direction and anatomical distribution of these alterations remain heterogeneous^50–53^. Our framework therefore does not predict a universal shift in excitation–inhibition balance in autism, but more generally predicts that deviations of network excitability from a scale-free operating regime can disrupt Weber-like scaling. It further predicts that individuals showing stronger violations of Weber-like scaling should exhibit greater deviations from scale-free neural dynamics, and that restoring dynamics toward this regime should shift behavioural scaling toward a constant Weber fraction. Whether the behavioural phenotypes observed in autism, Huntington’s disease and other conditions with altered perceptual or temporal scaling are accompanied by corresponding deviations in neural dynamics now provides a direct, independent test of the framework.

By linking theory, network dynamics, intracranial recordings, and behaviour, the present study provides a framework that can now be tested across individuals, brain states, and disease conditions. Combining direct measures of network excitability with simultaneous assessments of scale-free dynamics and perceptual scaling may further establish Weber-like behaviour as a quantitative readout of cortical dynamical state. More generally, Weber’s law may represent one behavioural manifestation of a broader computational consequence of scale-free neural dynamics. Scale-free systems lack a characteristic scale and therefore naturally encode relationships between inputs in relative rather than absolute terms. Critical dynamics may thus provide a general mechanism for maintaining scale-invariant computation across widely varying input magnitudes, with Weber-like discrimination providing an experimentally accessible instance of this principle.

## Author contributions

P.M.M. implemented and analysed the computational model, developed the software for the psychophysical experiments, contributed to the Methods, and revised the manuscript. R.T. conducted the psychophysical experiments, contributed to the Methods, and revised the manuscript. M.S. assisted with recruitment of suitable patients as well as identification and curation of the clinical patient data. M.H. provided clinical infrastructure and resources for recruitment and data acquisition at the Epilepsy-Center Berlin-Brandenburg. C.M. conceived and initiated the study, originated its central hypothesis, and developed the overarching theoretical framework, including the analytical derivation and the design of experiments and computational model; analysed the model and iEEG data; provided scientific leadership and supervision throughout the project; secured funding and resources; and led manuscript writing and revision. All authors reviewed and approved the final manuscript.

## Supplementary Materials

### Derivation of Weber’s law from scale-free neural response statistics

Here, we derive a general relationship between scale-free neural dynamics and Weber’s law. The central assumption is that neural responses are self-similar across stimulus intensities and can therefore be represented by a scale-family distribution. The derivation does not require a particular neural architecture, response distribution, or encoding mechanism.

Let s > 0 denote stimulus intensity and r the corresponding stochastic neural response. The encoding of the stimulus is described by the conditional response distribution

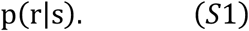

For the ideal observer, the ability to discriminate nearby stimulus intensities is determined by how strongly this response distribution changes with s.

A defining feature of systems near criticality is scale invariance. We therefore assume that changing stimulus intensity by a multiplicative factor *λ* > 0 rescales the neural response according to

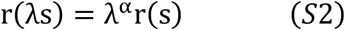

where *α* > 0 is a scaling exponent. This assumption states that stimulus intensity controls the characteristic scale of the response, while the shape of the normalized response distribution remains unchanged.

Equation S2 implies that the conditional response distribution has the scale-family form

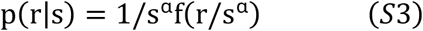

where f is an otherwise arbitrary normalized probability density. Thus, the derivation does not depend on the specific form of the response distribution.

The Fisher Information about the stimulus is generally given by^25,26^

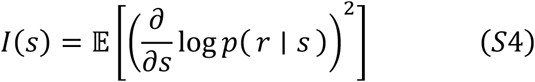

Substituting the scale-family response distribution (Equation S3) into the definition of Fisher information (Equation S4) yields

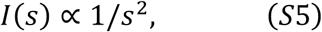

where the proportionality constant depends only on the scale-independent function f and is therefore independent of stimulus intensity.

For two nearby stimulus intensities s and s + Δs, local discriminability is approximated by^25,26^

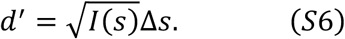

A just-noticeable difference (JND) corresponds to the stimulus difference Δ*s*_JND_ required to reach a fixed discrimination criterion, *d*’ = *d*’_0_. At this discrimination threshold, this provides

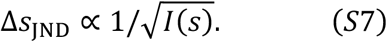

Substituting Equation S5 into Equation S7 leads to Weber’s law

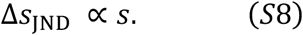

Therefore, scale-free neural response statistics are sufficient to generate Weber-like perceptual scaling. Conversely, when neural response statistics are not scale-free and cannot be represented by a scale-family distribution, the *I*(*s*) ∝ *s*^−2^ scaling no longer follows generally. Consequently, Weber’s law is no longer expected to emerge without an additional mechanism.

### Participants

#### Prospective psychophysics cohort

**Table S1:**
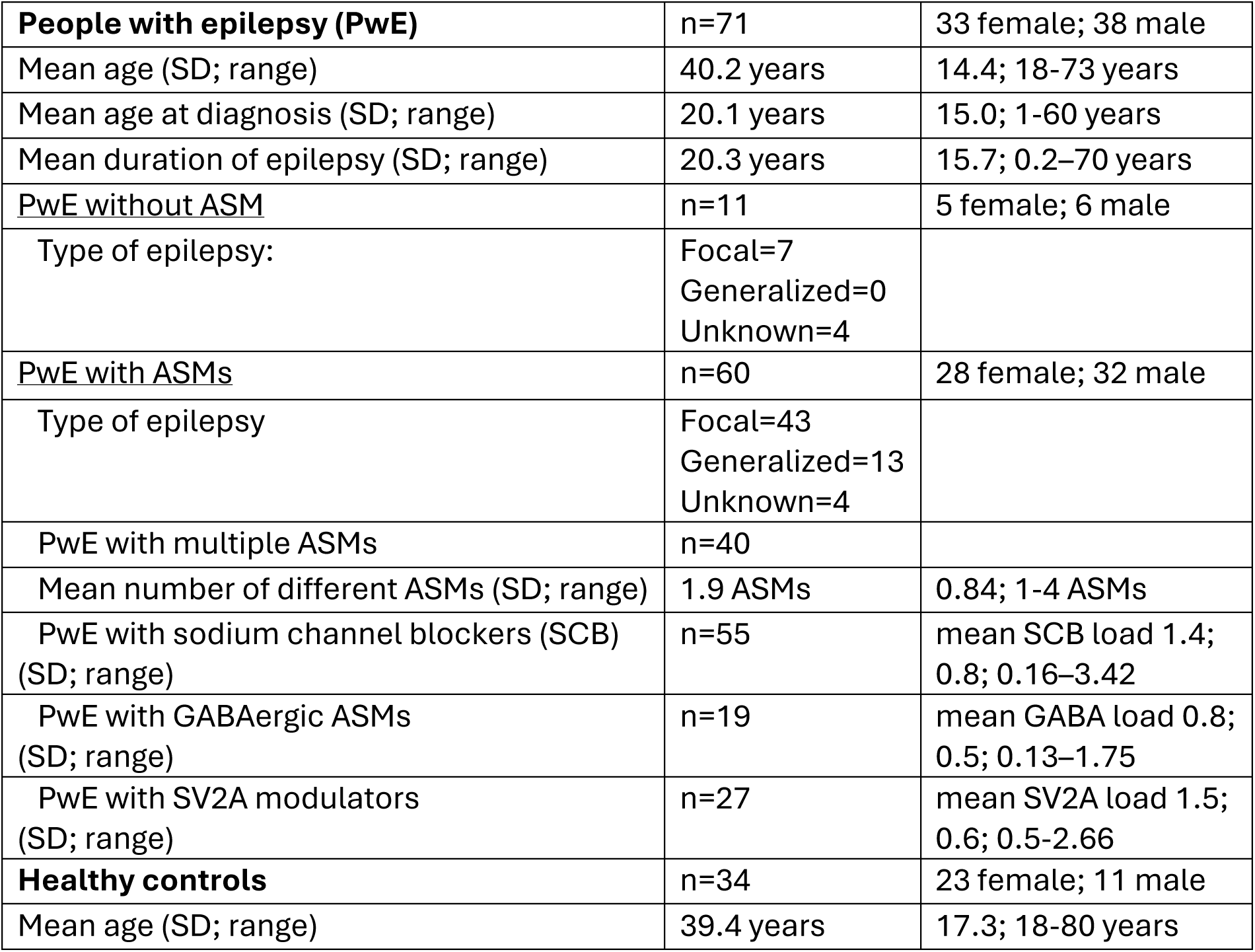
Demographic and clinical characteristics of prospective psychophysics cohort. ASM – antiseizure medication; SD – standard deviation; GABA – gamma-aminobutyric acid; SCB – sodium channel blockers.

#### Intracranial EEG cohort

**Table S2:** Demographic and clinical characteristics of the intracranial EEG cohort. ASM – antiseizure medication; SD – standard deviation; MRI – magnetic resonance imaging; iEEG – intracranial EEG; HS – hippocampal sclerosis; FCD – focal cortical dysplasia; others - low grade tumor, vascular lesions, lesions of unclear significance.

| People with epilepsy (PwE) | n=61 | 24 female; 37 male |
|---|---|---|
| Mean age (SD; range) | 30.8 years | 8.2; 16-55 years |
| Mean age at epilepsy onset (SD; range) | 14.3 years | 8.0; 1-36 years |
| Mean duration of epilepsy (SD; range) | 16.6 years | 10.8; 1-52 years |
| PwE with multiple ASM | n=47 |  |
| Mean number of different ASMs (SD; range) | 2.05 ASMs | 0.8; 1-4 ASMs |
| Mean ASM load – low ASM day (SD; range) | 1.91 | 2.03; 0-13.6 |
| Mean ASM load – high ASM day (SD; range) | 3.51 | 2.07; 0.8-15.2 |
| MRI findings | HS=5<br>Non-lesional=22 |  |
|  | FCD=7<br>Others=27 |  |
| Seizure onset localization | Temporal=38<br>Frontal=18<br>Occipital/parietal=5 |  |
| Seizure onset side | Left=37<br>Right=24 |  |
| Surgical outcome | Engel 1=37<br>Engel 2-4=19<br>No surgery performed=1<br>Information not available= 4 |  |

### Sample size calculation

Sample size was determined a priori for a two-sided independent-samples t-test comparing participant-level slopes of Weber fractions between participants with versus without ASM exposure. In the absence of prior data in epilepsy, the expected effect was informed by published psychophysical data from a clinical population showing altered adherence to Weber’s law^8^. Assuming mean slopes of −0.0025 and −0.0006, standard deviations of 0.0036 and 0.002, respectively, corresponding to Cohen’s d=0.65, 51 participants per group were estimated to provide 90% power at a two-sided significance level of α =0.05.

### Robustness of model findings under different DR

**Figure S1:**
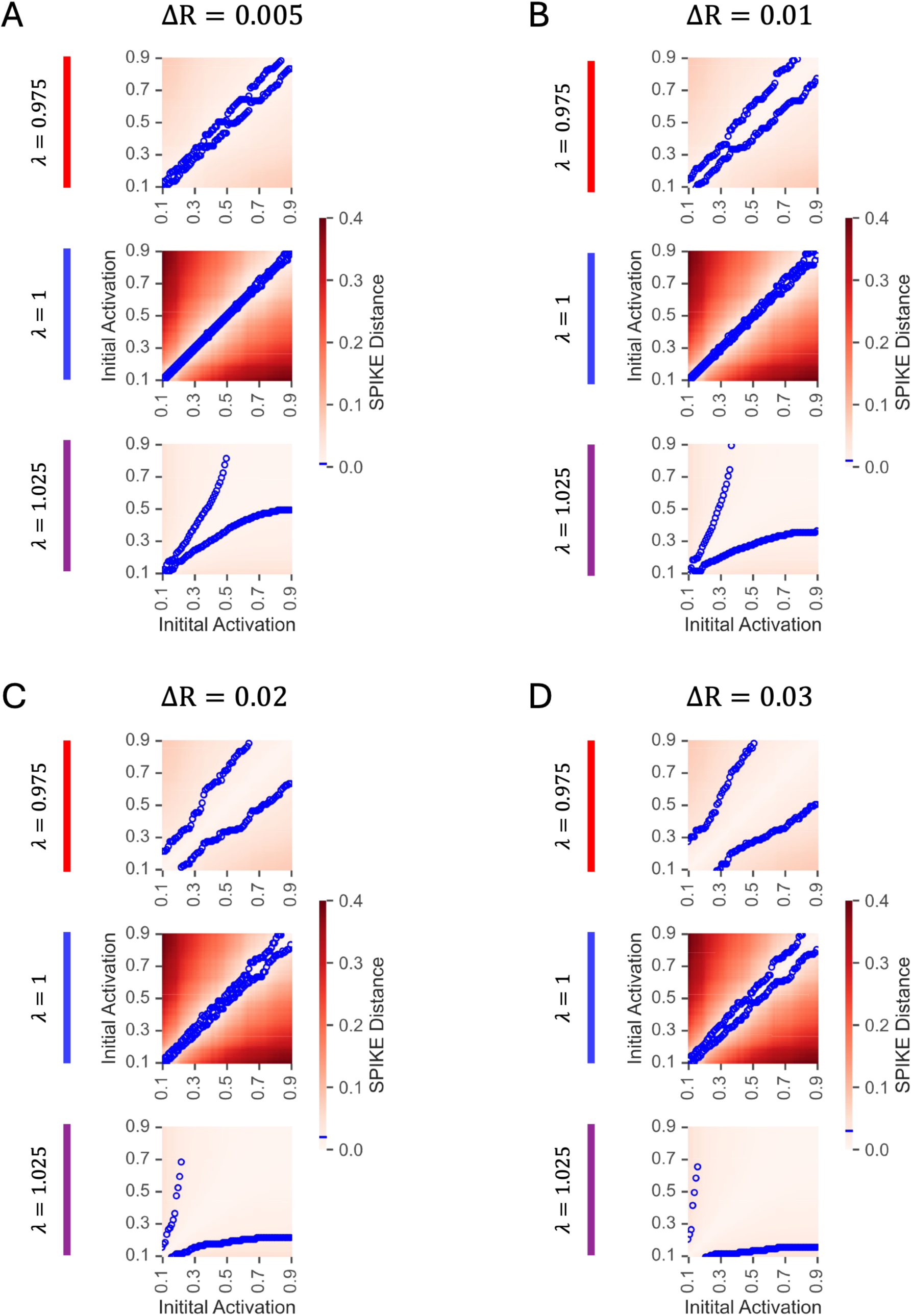
Spike distances as in Fig. 1D for different ΔR between simulations with different initial activation strengths for networks with *λ* ∈ {0.975, 1.0, 1.025}. For a fixed initial activation, the vertical (or horizontal) distance between two blue dots marks the just noticeable difference (JND) for this activation. Blue dots mark the first crossing of the response threshold: A, ΔR=0.005. B, ΔR=0.01. C, ΔR=0.02. D, ΔR=0.03.

**Figure S2:**
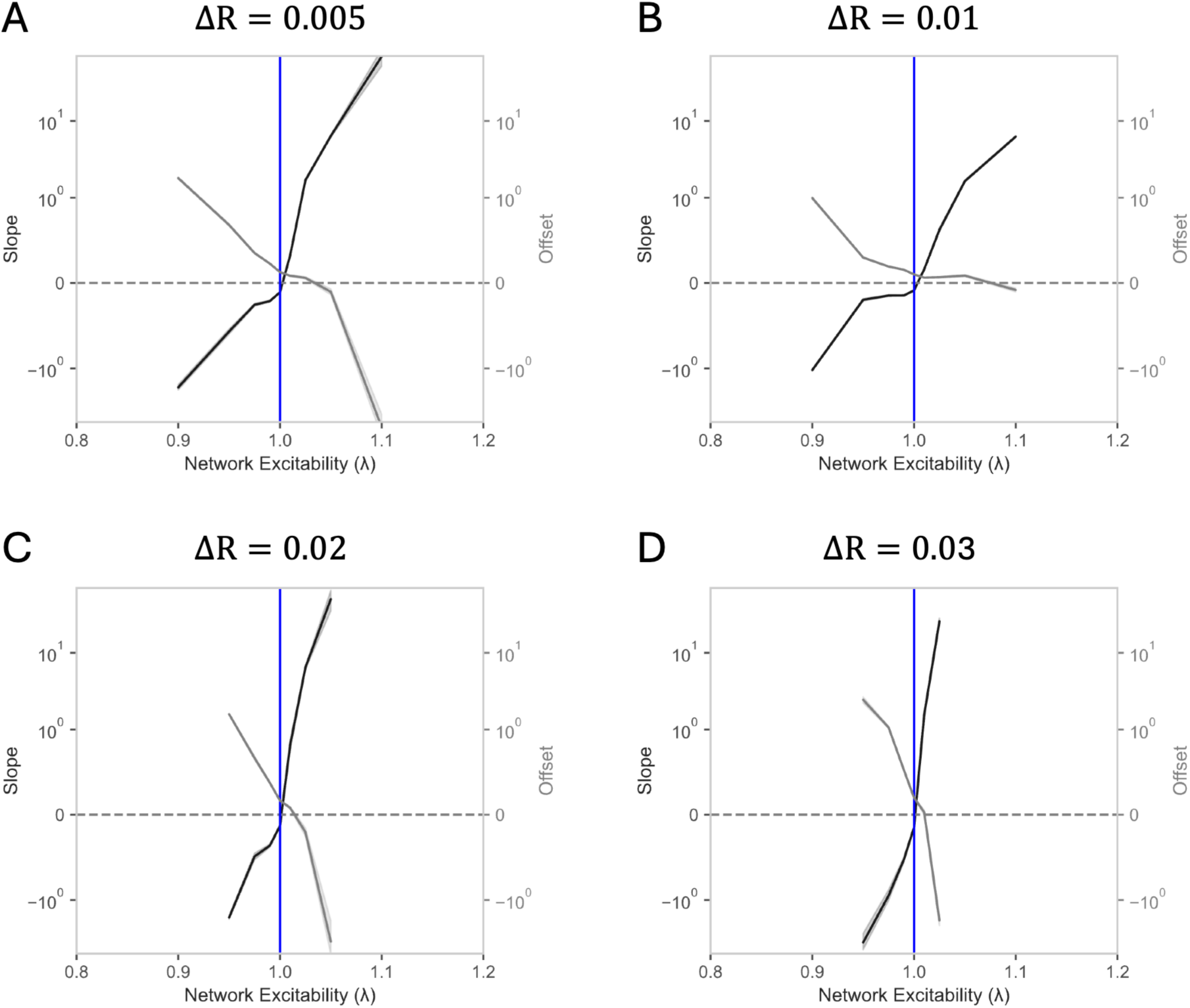
Fitted slope (black) and offset (gray) of the Weber fraction as a function of network excitability as in Fig. 1 E for different ΔR. For all conditions, Weber-like scaling emerges near *λ* ≈ 1, where the slope approaches zero.

**Figure S3:**
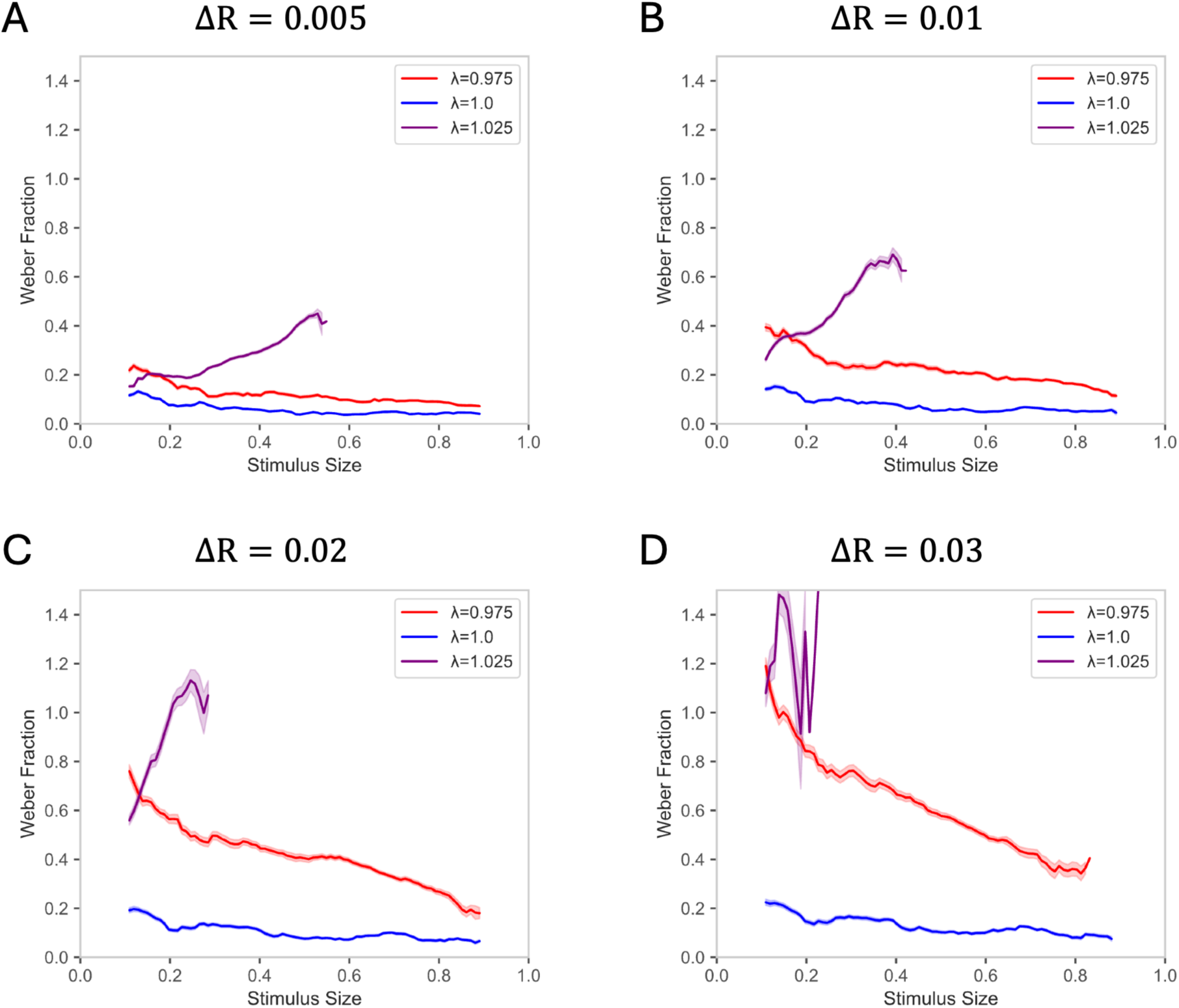
Weber fractions (JND divided by stimulus intensity, Δ *s*_JND_⁄*s*) for three different *λ* ∈ {0.975, 1.0, 1.025}, corresponding to subcritical, critical and supercritical dynamics, respectively, as in Figure 1F for different ΔR. Under Weber’s law, the Weber fraction is independent of stimulus intensity, corresponding to a slope of zero. Error bars indicate standard error. For ΔR=0.03 in panel D, the computable range is very small and thus slope estimates become less reliable.

**Figure S4:**
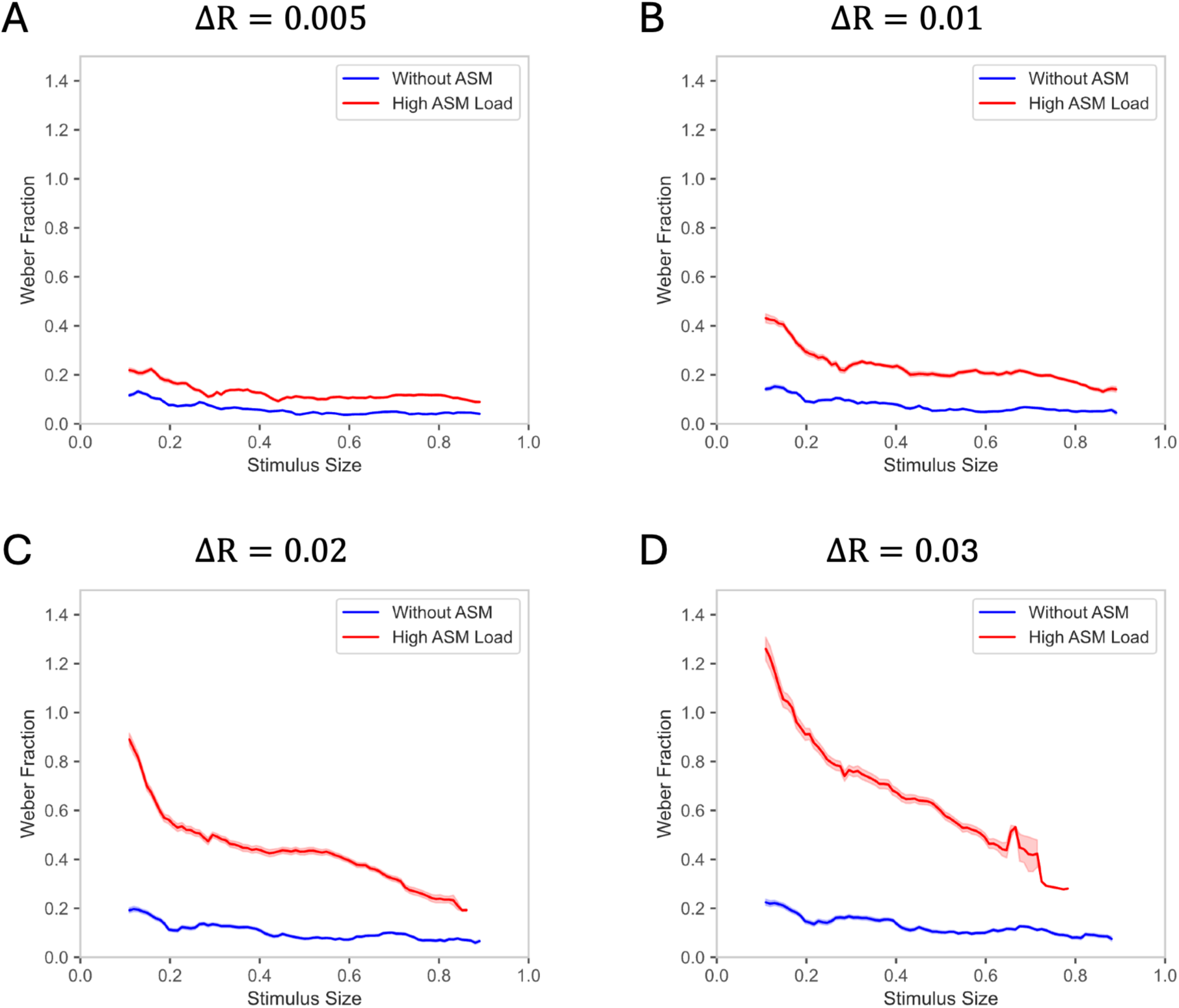
Weber fractions as a function of stimulus intensity in the network model without ASMs (blue) and under high ASM load (red, ASM load=3) as in Fig. 3A and for different ΔR.

**Figure S5:**
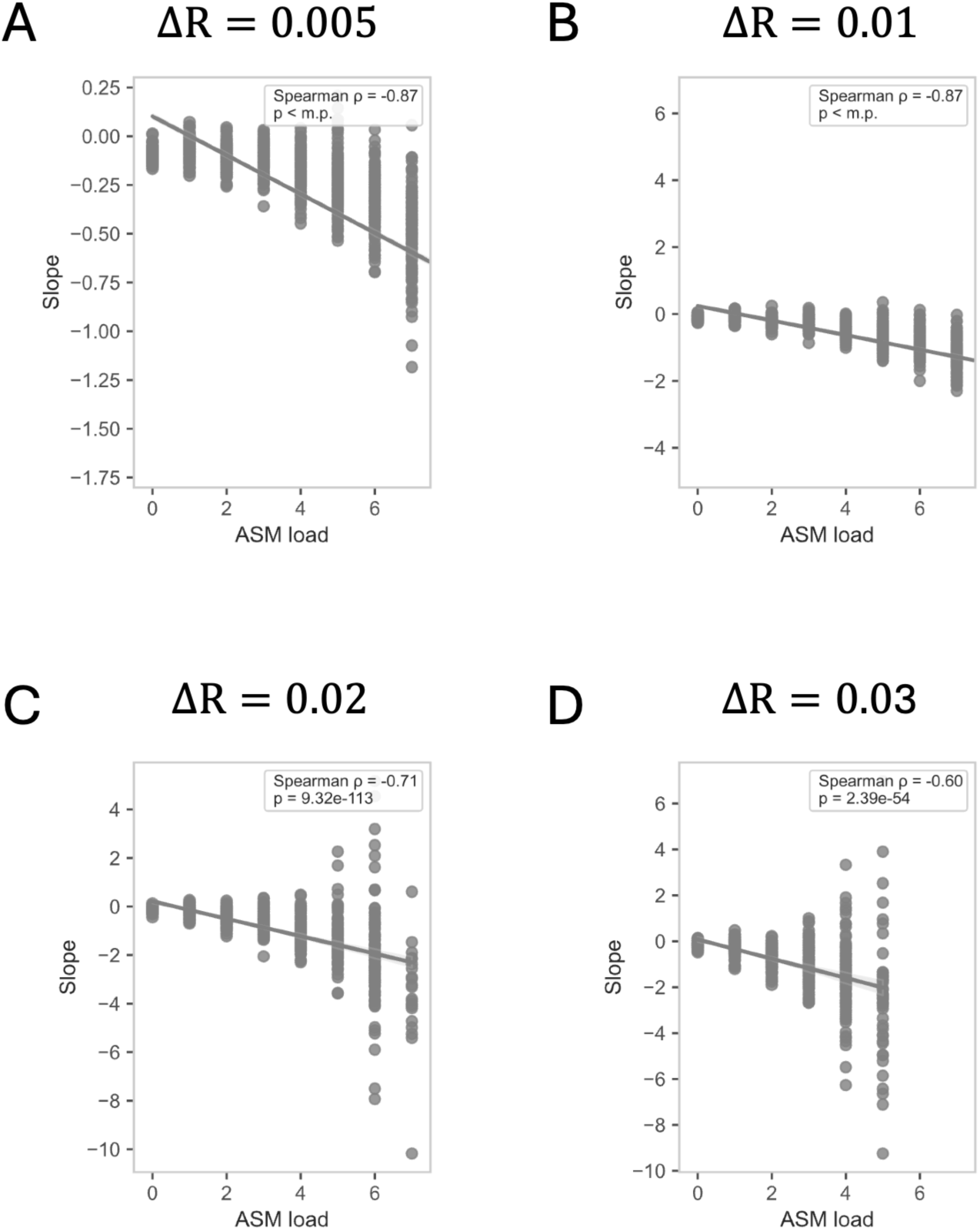
Relationship between ASM load and the fitted slope as in Fig. 3B for different ΔR. Increasing ASM load is associated with progressively more negative slopes, consistent with a shift toward subcritical dynamics. For higher values of ΔR, e.g., panel D, the threshold might never be reached for higher ASM loads, explaining the missing data points there. m.p. – machine precision.

**Figure S6:**
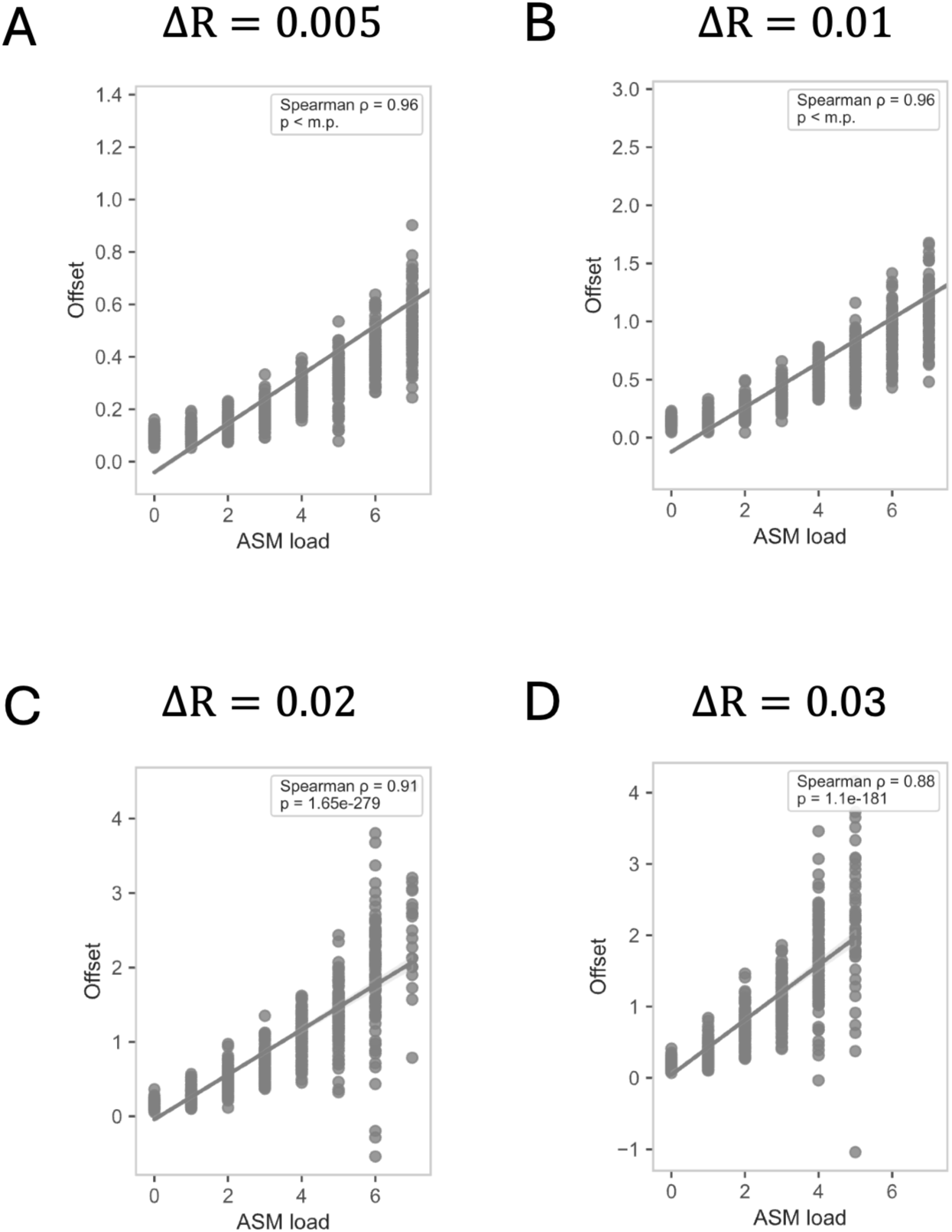
Relationship between ASM load and the offset as in Fig. 3C for different ΔR. Increasing ASM load is associated with progressively larger offsets, consistent with a shift toward subcritical dynamics. For higher values of ΔR, e.g., panel D, the threshold might never be reached for higher ASM loads, explaining the missing data points there. m.p. – machine precision.

### Robustness to participant-level fit quality

We assessed whether the relationship between ASM load and Weber-fraction slope depended on the *R*^2^ threshold used to retain participant-level Weber-fraction fits. In the line task, the association was highly stable across thresholds from *R*^2^ > 0 to *R*^2^ > 0.5, with Spearman correlations ranging only from *ρ* = −0.24 to *ρ* = −0.26. In the circle task, the association was consistently negative but increased in magnitude as fit quality increased, from *ρ* = −0.09 without an *R*^2^ exclusion criterion to *ρ* = −0.32 at the primary threshold of *R*^2^ > 0.3 and *ρ* = −0.39 at *R*^2^ > 0.5. Thus, the negative association between ASM load and Weber-fraction slope was not specific to the chosen *R*^2^ > 0.3 threshold; rather, exclusion of poorly fitted participant-level relationships increased the estimated effect in the circle task while leaving the line-task effect essentially unchanged.

**Figure S7:**
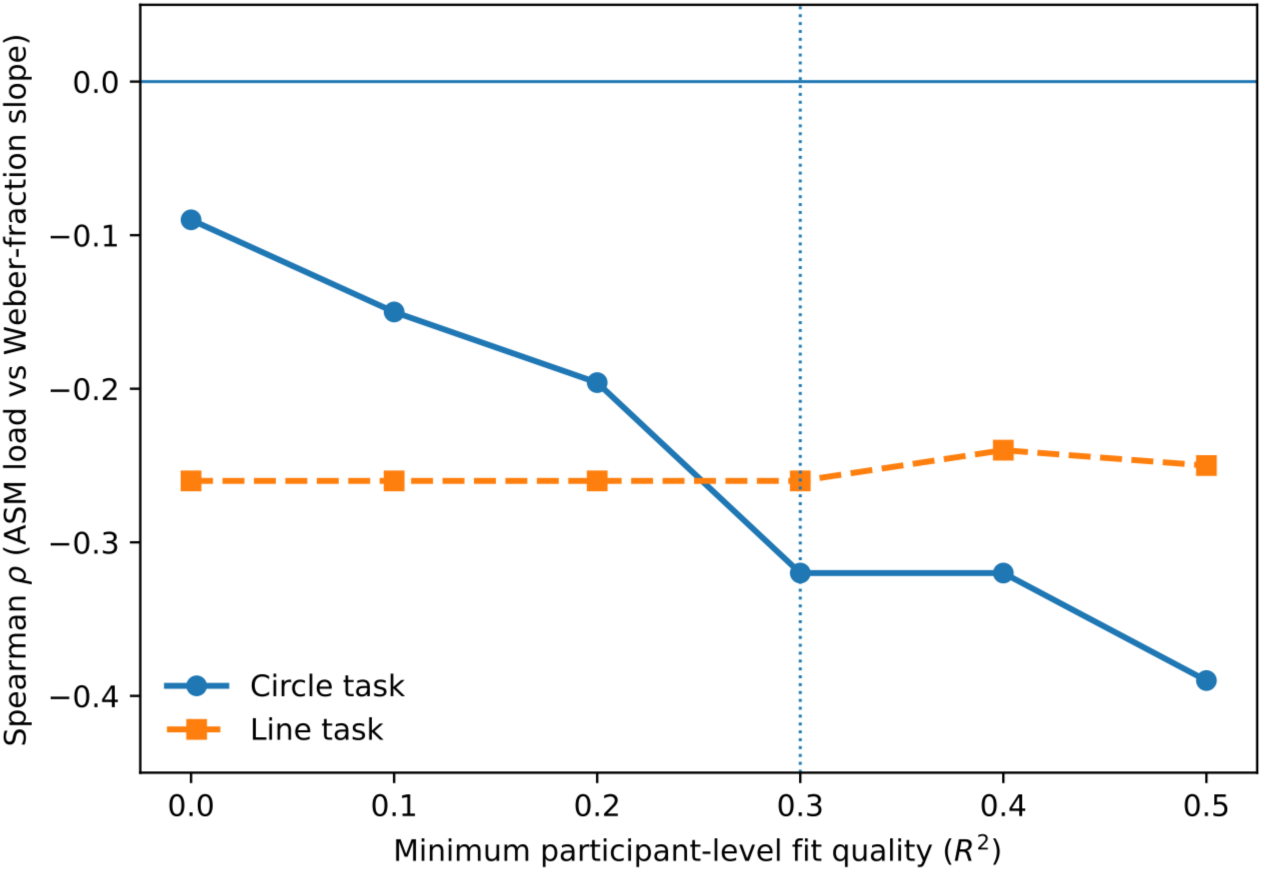
Robustness of the ASM–Weber slope relationship to participant-level fit quality. Spearman correlation between ASM load and Weber-fraction slope as a function of the minimum *R*^2^ required for inclusion of participant-level Weber-fraction fits. The dotted vertical line indicates the *R*^2^ > 0.3 criterion used for the primary analysis. The association remained consistently negative in both tasks. In the line task, effect estimates were nearly invariant to the fit-quality threshold, whereas in the circle task the magnitude of the association increased as poorly fitted participant-level relationships were excluded.

